# Decoding neural dynamics of respiratory interoception

**DOI:** 10.64898/2026.12.07.771891

**Authors:** Martina Saltafossi, Teresa Berther, Jana Fehring, Riccardo Bianco, Leah Banellis, Niia Nikolova, Micah G. Allen, Daniel S. Kluger

## Abstract

Interoception, the sensing and the perception of signals from within the body, is central to homeostasis, emotion, and mental health. Respiration offers a unique window into interoception, as it is both automatic and under voluntary control, and individuals differ markedly in how sensitively they perceive changes in inspiratory load. Previous neuroimaging work has identified regions engaged by inspiratory loads, yet the temporal and spectral dynamics of respiratory interoception and their relationship with perceptual sensitivity remain unknown. Here, we recorded high-resolution magnetoencephalography (MEG) data from thirty-six healthy participants while they completed the Respiratory Resistance Sensitivity Task (RRST). Multivariate decoding of source-reconstructed neural activity across a brain-wide interoceptive network reliably distinguished loaded from free breaths and generalised across participants in leave-one-subject-out (LOSO) cross-validation. Time-frequency decoding revealed two distinct components, namely an early alpha-band component in sensorimotor and midcingulate regions and a later gamma-band component in posterior cingulate, precuneus, and caudate. Decoding strength was not significantly related to perceptual threshold or slope and likely denoted load intensity rather than individual interoceptive sensitivity. Within a predictive processing framework, these findings are consistent with a cascade from early sensorimotor comparison of expected and actual respiratory feedback to later, higher-order appraisal of bodily signals. They further suggest that the neural encoding of an interoceptive signal and its perceptual appraisal could be partly dissociable, a gap that may contribute to the mismatch between physiology and symptoms in dyspnea and anxiety disorders.

## Introduction

Interoception refers to the conscious and unconscious processing of signals originating from within the body (Berntson & Khalsa, 2021; Khalsa et al., 2018). Extensive research has shown that these bodily signals - primarily cardiac, respiratory, and gastric rhythms - continuously modulate and shape brain activity (Berther, et al., 2026; Kluger & Gross, 2021; Kluger et al., 2023 - for a comprehensive review see Engelen et al., 2023). Beyond maintaining homeostasis and enabling allostasis, information about the internal state of the body profoundly influences emotion regulation and self-awareness (Craig, 2003; Nikolova et al., 2025; Seth, 2013). Accordingly, disruptions of interoceptive processing are increasingly recognised as a transdiagnostic mechanism conferring shared vulnerability across affective and anxiety disorders (Nord & Garfinkel, 2022; Nord et al., 2021; Saltafossi et al., 2025). Across the body’s different organ systems, respiration (and the interoceptive processing thereof) occupies a special position: It is both automatically regulated and uniquely accessible to conscious, voluntary control, making it a privileged window onto the interplay between bodily states and cognition (Andrews & Dockree, 2026). For example, through respiratory heart rate variability (rHRV), cardiac activity is continuously entrained by the breathing cycle (Menuet et al., 2025), such that voluntary changes in breathing pattern can modulate autonomic states like the elevated heart rate accompanying stress or anxiety (Kluger et al., 2025; Zaccaro et al., 2018). It is also partly for this reason that respiration has become a target for clinical intervention: Treatments for panic disorders and related conditions combine interoceptive exposure with various forms of breathing training, which act not only on the physiological state itself but on how bodily sensations are appraised and interpreted (Cristaldi et al., 2026; Schoeller et al., 2024).

Respiratory interoception, or *respiroception,* refers to the detection and conscious perception of sensations arising from the act of breathing, and has long been experimentally probed using inspiratory resistive load tasks. Here, a mechanical obstruction is introduced into a breathing circuit and participants are required to detect, discriminate, and/or rate the resulting sensation (Dahme et al., 1996; Gottfried et al., 1978; Nikolova et al., 2022; Noble et al., 1971; Paulus, 2013). The sensations elicited by such manipulations originate from a heterogeneous set of afferents: Mechanoreceptors, chemoreceptors, and nociceptors across the chest wall, lungs, airways, and blood vessels, alongside receptors signalling airflow and pulmonary stretch (Davenport & Vovk, 2009; Nishino, 2011). This afferent activation is mediated by brainstem and midbrain nuclei in the medulla and pons, such as the nucleus tractus solitarii (NTS) and periaqueductal grey (PAG), and relayed onward through subcortical structures including posterior subregions of the thalamus and amygdala (Davenport & Vovk, 2009; Faull & Pattinson, 2017; Faull et al., 2015, 2016; Hayen et al., 2017). From there, two partly dissociable processes are thought to shape the resulting percept, and neuroimaging findings map closely onto this distinction (Davenport & Vovk, 2009): *Discriminative* processing - awareness of the temporal and intensity characteristics of the respiratory input - depends on projections to sensorimotor and opercular cortices. *Affective* processing - its evaluative qualities of the input or how it feels - recruits the amygdala, anterior cingulate, and insular cortices (Banzett et al., 2000; Davenport & Vovk, 2009; Faull et al., 2018; Peiffer et al., 2001). Together with the thalamus and cerebellum, these structures constitute the distributed network typically recovered by respiratory load paradigms, overlapping with the pathways implicated in interoceptive processing more generally (Critchley et al., 2004; Saltafossi et al., 2025). Complementary evidence comes from observations of the respiratory-related evoked potential (RREP) elicited by brief inspiratory occlusions, which quantifies the arrival and subsequent processing of afferent respiratory information in the cortex (Chan & Davenport, 2010). Early components (< 130 ms post stimulus onset) localise to sensorimotor and frontal regions and reflect first-order sensory processing, whereas later components (> 150 ms) arise from frontal and parietal cortex and index higher-order evaluation (Davenport et al., 1986, 1996; von Leupoldt et al., 2010) - tracing the temporal sequence of respiratory sensation within the timescale of a single breath.

Rather than the mere detection of an inspiratory load, however, recent computational work has recast respiroception as an inferential process (Allen et al., 2023; Brændholt et al., 2023; Nikolova et al., 2025): Under predictive processing accounts, the respiratory percept results from integration of top-down expectations with bottom-up prediction errors, signalling, for instance, a change in the airway resistance (Allen et al., 2023; Harrison et al., 2021). Moreover, each prediction error is weighted by its precision or inverse uncertainty (Ainley et al., 2016; Harrison et al., 2021). Within this hierarchical framework, the respiratory resistance sensitivity task (RRST) was developed, employing an adaptive Bayesian procedure that selects, on each trial, the inspiratory obstruction expected to be most informative about the participant’s interoceptive sensitivity (Courtin et al., 2026; Nikolova et al., 2022). Precision-weighting is widely proposed to be implemented through neural oscillations, with lower frequency rhythms carrying top-down predictions and higher frequency activity conveying ascending prediction errors (Arnal & Giraud, 2012; Bastos et al., 2012; Bastos et al., 2015). If respiroception is part of the inferential hierarchy in this sense, its signatures should be detectable spectrally (as oscillations in the time-frequency domain) as well as spatially (across the cortex). Converging evidence supports this proposal at both levels: Cortical microstructure in the insular, cingulate, and primary sensory cortices scales with perceptual sensitivity and precision in detecting inspiratory loads (Nikolova et al., 2025), while anticipated breathing resistance modulates anterior insular and cingulate responses in a manner that varies with trait anxiety (Harrison et al., 2021; Stoeckel et al., 2018). Building on such findings, Jelinčić and colleagues (2021) proposed that the respiroceptive hierarchy is spectrally organised across the frequency spectrum: Faster rhythms arising in higher cortical layers are coupled with slower rhythms in limbic areas, which process and relay afferent signals, reflecting continuous feedforward and feedback exchange. Limbic structures are in turn coupled with brainstem and midbrain nuclei (i.e., NTS and PAG), where prediction formation and descending modulation are thought to occur, and the cerebellum generates high frequency activity supporting the motor response to respiratory load. Although formulated for studies of dyspnea (breathlessness), these anatomically specific spectral predictions are highly likely to apply to inspiratory load processing more broadly. Explanatory models of breathlessness based on predictive processing stretch back decades, and have recently been made anatomically explicit: Corollary discharge from brainstem respiratory neurons is proposed to reach the anterior insula, where expected and actual airflow are compared, before being routed to the orbitofrontal cortex for appraisal and to the premotor cortex for motor adjustments (Assi et al., 2026). Computational accounts involving brain oscillations, by contrast, have yet to be tested directly.

Testing such a model requires resolving respiratory load processing in the time, frequency, and anatomical dimensions at once - a combination no single recording modality has been able to provide so far. Haemodynamic imaging (fMRI) localises the respiroceptive network but is far too slow for its sub-second dynamics, whereas scalp electroencephalography (EEG) resolves that timescale but lacks the spatial precision to localise deep and subcortical sources. Consequently, the frequency-specific dynamics of load processing, and how they relate to individual differences in respiroception, remain unknown. In this study, we exploit the high temporal and spatial resolution of MEG as well as highly sensitive multivariate decoding to quantify neural signatures of respiroception along three main aims: (i) to establish whether the neural/oscillatory processing of respiratory loads can be decoded from activity across a brain-wide interoceptive network; (ii) to characterise which frequencies, at which times, and which regions drive this decoding - the spatio-spectral fingerprints of load processing; and (iii) to relate these oscillatory signatures back to interoceptive sensitivity, quantified as perceptual threshold and slope with the RRST, using brain-behaviour correlations.

## Results

### Behavioural performance

In a first step, we quantified participants’ behavioural performance during the respiratory interoception task using psychometric modelling. The RRST requires participants to compare two sequential inhalations and identify which contains a resistive load (Fig. 1a), employing an adaptive Bayesian thresholding procedure known as the psi method (Kontsevich & Tyler, 1999). Adjusting stimulus selection based on participants’ responses, the psi method maintains a joint probability over threshold and slope of the assumed psychometric function and on each trial presents the stimulus intensity expected to be maximally informative for these parameters, updating distribution after each response. This yielded a trial-by-trial convergence on participants’ thresholds, which stabilised around trials 20-40 in all participants (Fig. 1e). For group-level inference, we fit a hierarchical Bayesian model to the raw trial-wise obstruction rather than analyse the parameter estimates returned by the psi procedure (Courtin et al., 2026). Overall, the mean threshold was 88.44% obstruction (stimulus intensity at 75% correct responses; SD = 1.47%; Fig. 1c and 1f), and the mean slope (i.e., steepness) was 10.73 (SD = 1.48; Fig. 1d), corresponding to interoceptive sensitivity and precision respectively. As a check on the robustness of the task and as a more detailed analysis of the type 1 performance, we further examined the relationship between choice accuracy, stimulus intensity and reaction times. On correct trials, stimuli were easier (i.e., greater % obstruction) and responses were faster (Supplementary Information, Fig. S1b-c). Concerning metacognitive indices (i.e., type 2 performance), we first explored confidence ratings that were in general higher for easier trials (i.e., greater obstruction; Fig. S1d). Then, we additionally computed the area under the type 2 receiver operating characteristic (aROC) curve as a measure of metacognitive sensitivity, reflecting the degree to which confidence discriminates between correct and incorrect responses. Whereas perceptual performance was held constant at 70-80% accuracy by the adaptive staircase, aROC estimates ranged from 0.53 to 0.84 (Fig. S1e), indicating that participants differed substantially in how well their confidence tracked the accuracy of their decision, despite performing at comparable levels.

**Fig. 1.**
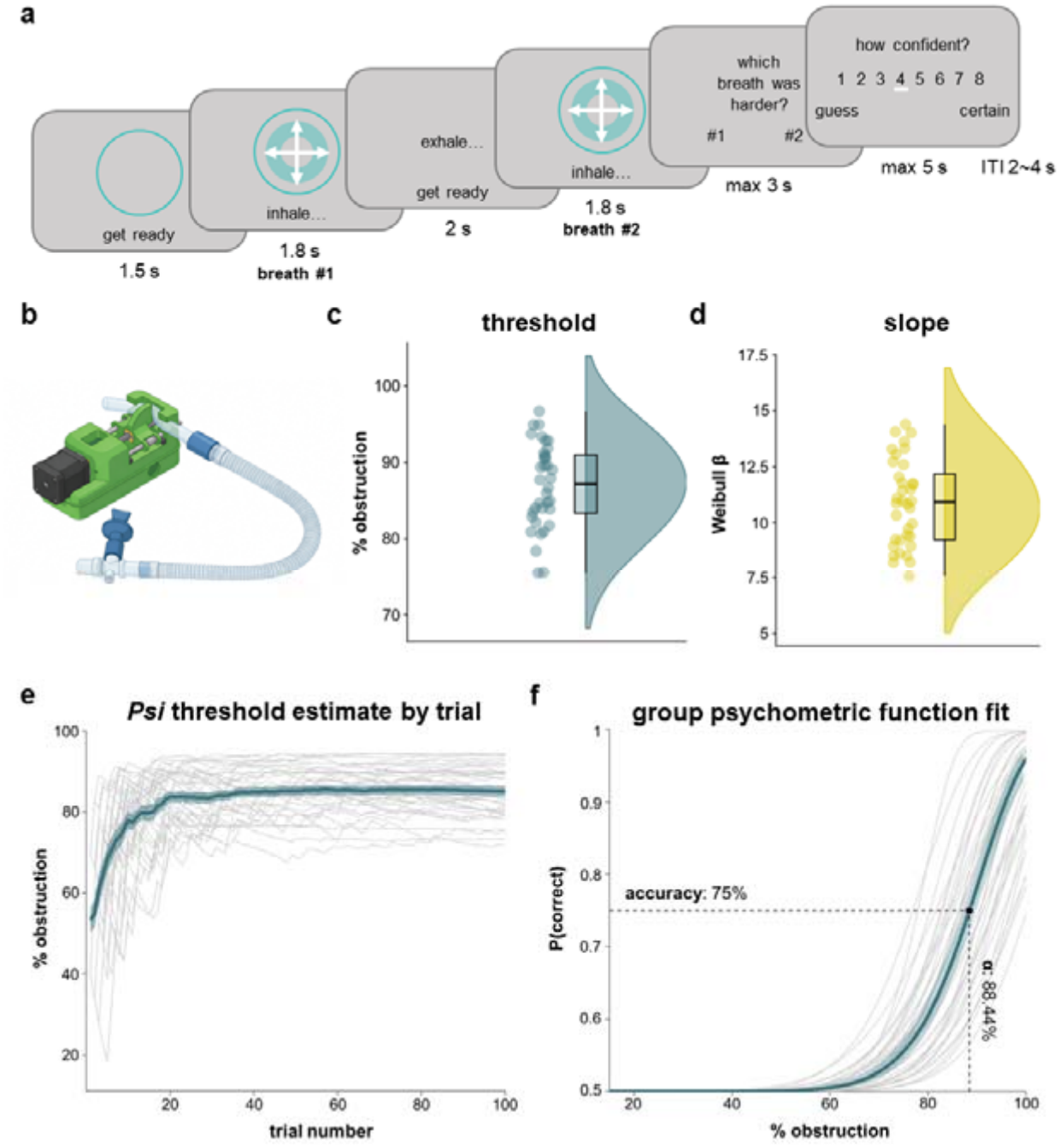
RRST apparatus and psychometric modelling results. **a**, 2-intervals forced choice (2IFC) trial structure. On each trial, participants took two sequential breaths, paced to the expansion of a visual ring. A resistive load was randomly applied to the first or second breath. Participants indicated via button press which breath felt more difficult and then rated their confidence. Across trials, the difference between the loaded events is adaptively controlled using a psi psychophysical staircase procedure. **b**, The hardware consists of a custom 3D-printed apparatus capable of delivering finely graded inspiratory loads by means of a stepper motor that drives a wedge to compress the silicone tubing. **c**, Individual threshold estimates obtained by fitting the trial-level data with a Weibull psychometric function using Bayesian hierarchical model. **d**, Individual slope levels reflecting curve steepness (β) resulting from the psychometric fitting procedure. **e**, Trial-by-trial psi threshold estimates for all participants: Light grey lines showing individual stimulus traces indicating the percentage of obstruction, the bold teal line represents the grand-mean obstruction on each trial ± SEM. **f**, Grand-mean psychometric function fit (bold teal line as posterior median, 65% credible interval) depicting average thresholds (α) around 88% obstruction for 75% accuracy.

### Network-wide decoding of respiratory interoception

Having established that participants reliably discriminated loaded from free breaths at the behavioural level, we next examined neural signatures of respiratory interoception. Using a linear discriminant analysis (LDA) classifier applied to MEG source-level time-frequency data across 42 literature-based ROIs, we asked whether multivariate patterns of neural activity within this predefined interoceptive network could distinguish loaded vs free breaths and, if so, which time-frequency information would drive this distinction (Fig. 2a).

**Fig. 2.**
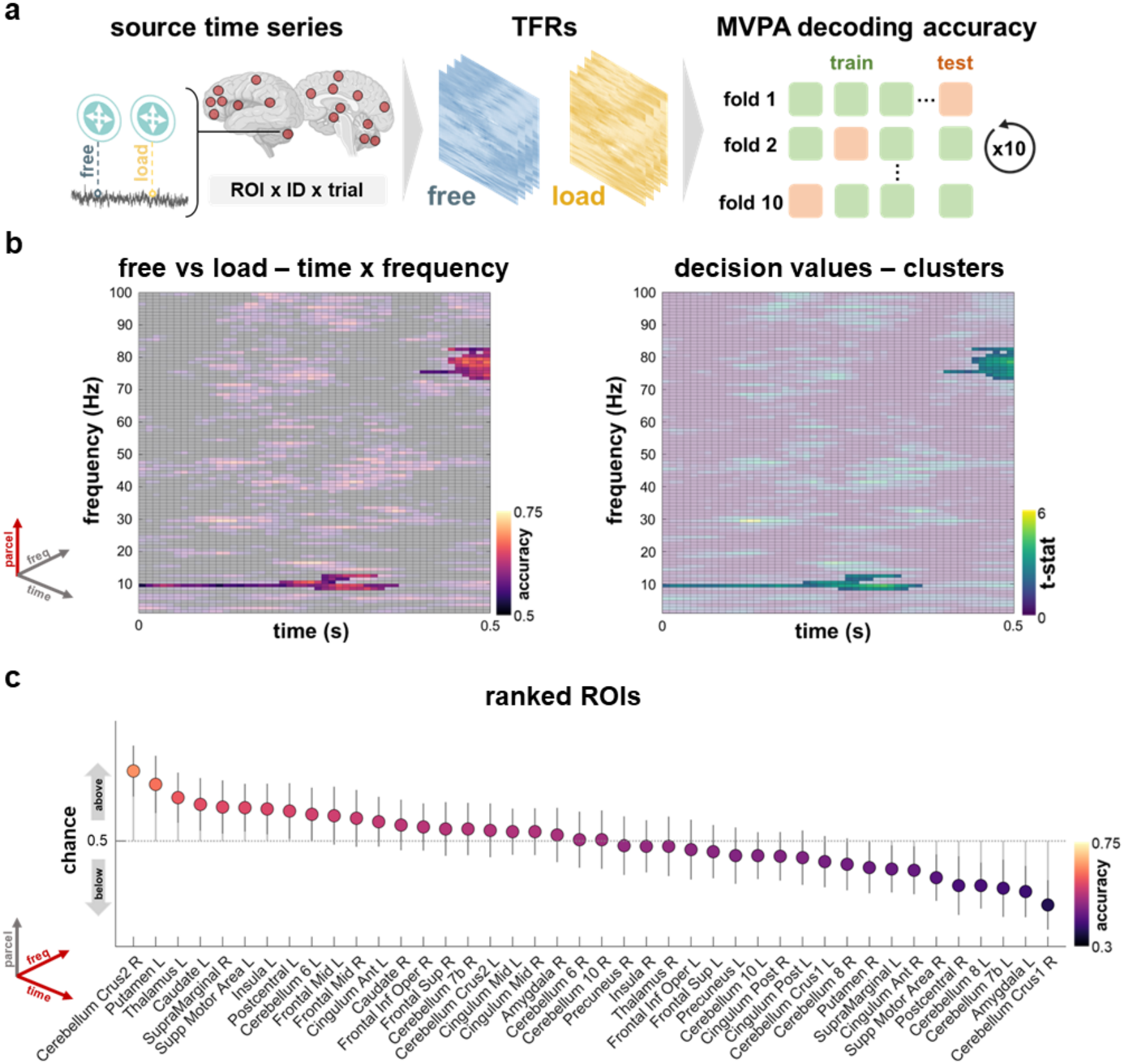
MVPA classification of free vs loaded breaths on time-frequency data. **a**, Time-frequency representations of the source-localised MEG signals were computed for both free and loaded breaths. The source-level data were parcellated using the AAL116 atlas (Tzourio-Mazoyer et al., 2002) and restricted to a set of 42 literature-based ROIs. An LDA classifier was applied with 10-fold cross-validation (repeated 10 times) to decode the two conditions, yielding classification accuracy across frequencies (1-100 Hz) and time (0-0.5 s). **b**, Left: Time-frequency accuracy map (using parcel information as features) highlighting spectral and temporal windows that best discriminate free from loaded breaths; the overlaid mask marks the significant clusters identified by a cluster-based permutation test on the LOSO decision values (see Fig. 5a). Right: Corresponding *t*-statistic map (*d* free vs *d* load; one-sided, cluster-corrected *p* < .05) from the cluster-based permutation test, showing the strength and time-frequency location of the free vs load decoding effect across the group. Here, the difference (Δ*d* = *d* free - *d* load) provides a measure of generalisation, with positive values reflecting stronger correct-direction separation. **c**, Ranked decoding accuracy for individual ROIs, with time and frequency combined information as features. ROIs are ordered by their contribution to discriminating the two conditions. Dots indicate colour-mapped accuracy, error bars show the SEM across cross-validation repetitions; dotted line marks chance level (0.5).

In this first analysis, ROI activity served as the classifier features, yielding decoding accuracy at each time-frequency point. The two conditions could be clearly decoded above chance (accuracy > 0.5), peaking at 75%, with discriminative information concentrated in the alpha (7-14 Hz) and gamma (40-100 Hz) bands (Fig. 2b, see section Multivariate, spatio-spectral fingerprints of respiratory interoception section - Results). The accuracy map indicates that information distinguishing the two conditions is distributed across time and frequency, but it does not by itself establish which of these time-frequency regions differ consistently across participants. To provide statistical inference on this question, and at the same time, to test *whether the group-level free vs load pattern generalises to unseen individuals*, we computed individual decision values (*d*) using a leave-one-subject-out (LOSO) approach. For each participant, the classifier was trained on all remaining participants and applied (i.e., tested) to the left-out participant’s data, yielding a signed *d* for their free and their load time-frequency patterns (Fig. 5a). The difference between the resulting *d* (Δ*d* = *d* free - *d* load) indexes how strongly the group-level distinction separates the two conditions in each individual, with positive values reflecting correct-direction separation. Submitting Δ*d* to a cluster-based permutation test revealed two significant positive clusters (Fig. 2b): one in the alpha-band (8-12 Hz, 0-0.36 s, *p* < .05) and one in the gamma-band (73-82 Hz, 0.4-0.5 s, *p* < .05), closely matching the spectral windows identified by the accuracy map.

We next asked which regions carried such discriminative information, by ranking individual ROIs according to their decoding accuracy, this time using each region’s combined time X frequency pattern as features. Above-chance decoding was distributed across the network, with the right cerebellum (Crus II) and several subcortical structures (left putamen, thalamus, and caudate) contributing most strongly (Fig. 2c). Together, these results demonstrate that the predefined interoceptive network reliably distinguishes loaded from free breaths, validating source-level MVPA as a sensitive approach for probing interoceptive processing. To benchmark this sensitivity, we ran a cluster-based permutation test - contrasting free and loaded trials - directly on the ROI-averaged power spectra. This univariate analysis revealed only a single significant positive cluster confined to the gamma range (*p* < .025; Fig. S5a), in contrast to the richer alpha- and gamma-band structure recovered by the MVPA, further confirming that source-level MVPA provides a more sensitive readout of the free vs load distinction than conventional univariate analysis.

### Multivariate, spatio-spectral fingerprints of respiratory interoception

Motivated by the alpha and gamma effects in the network-wide analysis, we characterised the spatial and temporal profile of decoding within each band separately. We focus here on the alpha and gamma-bands, which carried the strongest discriminative information; the remaining bands (delta, theta, and beta) are reported in the Supplementary Information (Figs. S2-S4). Within the alpha-band, the two conditions were decoded above-chance throughout the post-stimulus window, using the 42 ROIs as features (Fig. 3a). Ranking ROIs by their individual decoding accuracy identified left insula, postcentral gyrus, putamen, supplementary motor area and anterior cingulate as the most discriminative regions (Fig. 3b), and time-resolved decoding of these five regions - classified from their within-band spectral profile - revealed heterogeneous temporal dynamics: some regions (e.g., supplementary motor area, postcentral gyrus and anterior cingulate) showed sustained above-chance decoding, whereas others (insula and putamen) displayed transient, on-off dynamics, with accuracy rising and falling across the window (Fig. 3c).

**Fig. 3.**
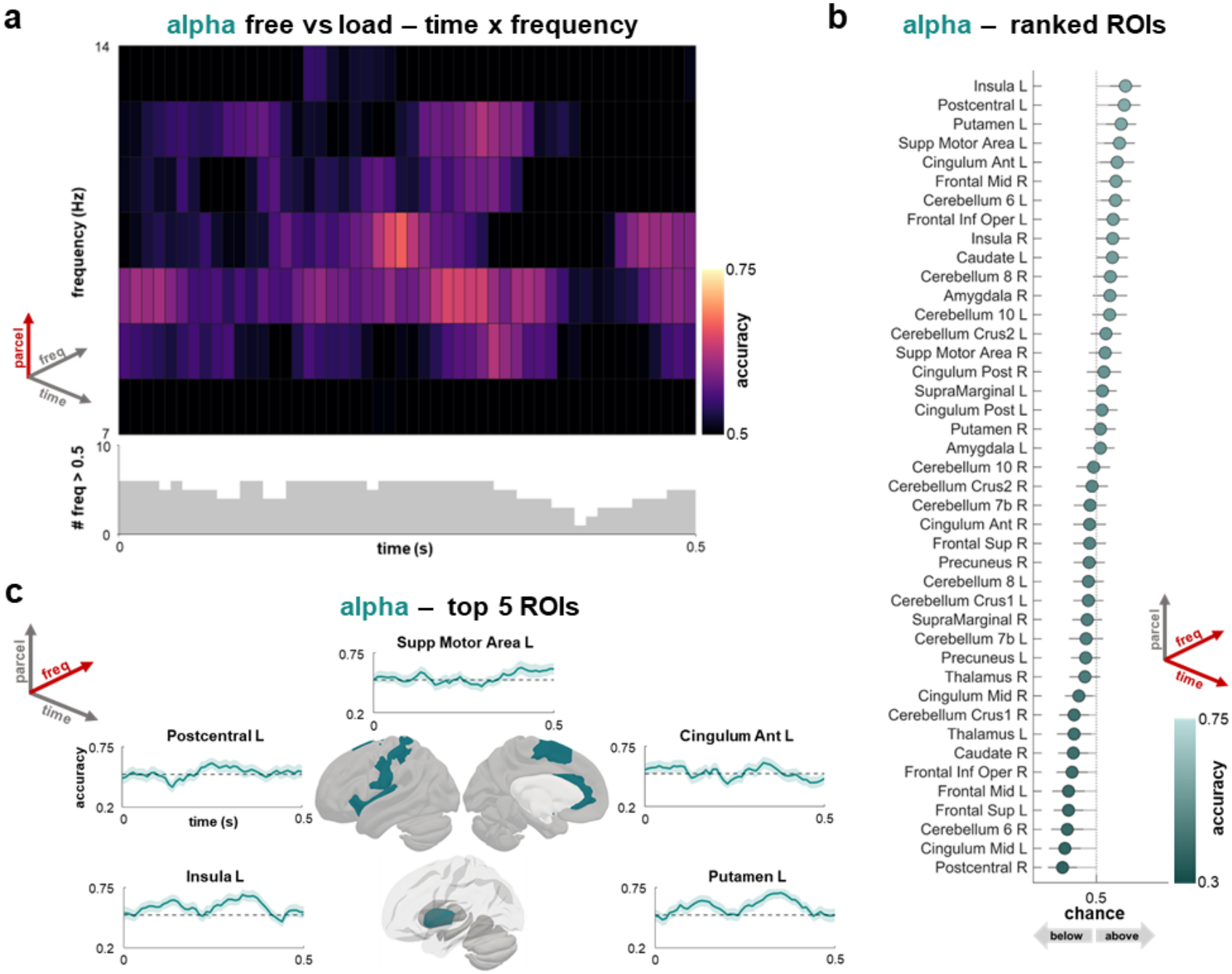
Alpha-band decoding of free vs loaded breaths. **a**, Top: Time-frequency accuracy map showing cross-validated LDA decoding accuracy at each time-frequency point (alpha-band: 7-14 Hz), using the 42 ROIs as features. Bottom: Histogram shows the number of frequency bins exceeding chance level (> 0.5) per time bin. **b**, Per-ROI decoding accuracy, with each parcel classified independently using its time-frequency profile as features. ROIs are ranked by accuracy (colour-mapped), error bars show SEM across cross-validation repetitions, and the dotted line marks chance (0.5). **c**, Time-resolved decoding accuracy for the five most discriminative ROIs (shown on a template brain), classified using their within-band spectral profile as features. Shaded areas denote SEM across repetitions and the dashed line marks chance.

A comparable analysis in the gamma-band yielded a more scattered decoding pattern across the time-frequency map, with a marked dip in accuracy at the onset of the window before discriminative information emerged (Fig. 4a). Here, the left caudate, right cerebellum (VIIb and Crus II), left supplementary motor area and posterior cingulate ranked as the most discriminative regions (Fig. 4b). Time-resolved decoding of these regions was noticeably ‘noisier’ and less temporally structured than in the alpha-band, lacking a consistent profile across regions (Fig. 4c). Notably, the left caudate and right cerebellum ranked among the top regions in both the network-wide (Fig. 2c) and gamma-band analyses, suggesting a consistent role in discriminating loaded from free breaths.

**Fig. 4.**
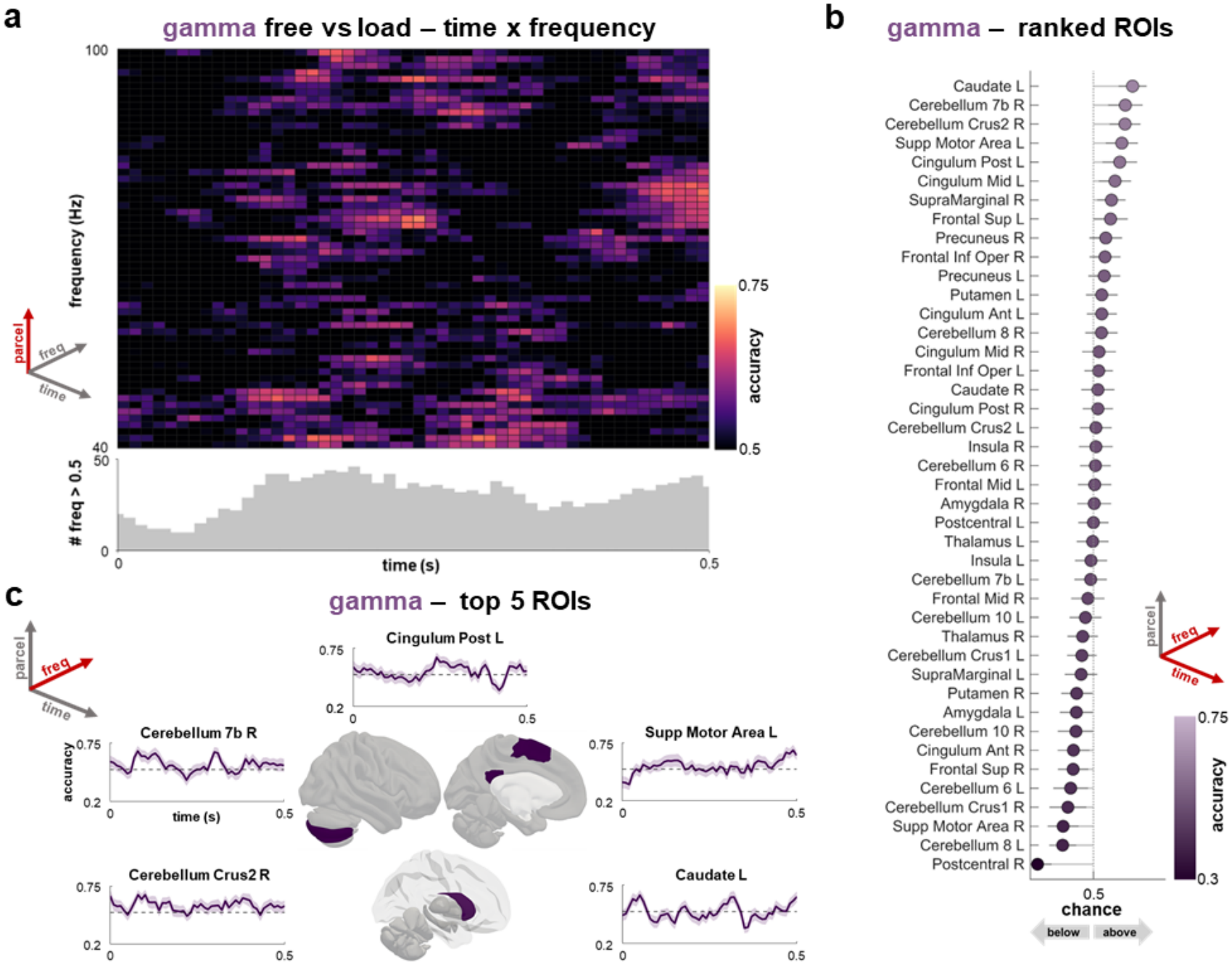
Gamma–band decoding of free vs loaded breaths. **a**, Top: Time-frequency accuracy map showing cross-validated LDA decoding accuracy at each time-frequency point (gamma-band: 40-100 Hz), using the 42 ROIs as features. Bottom: Histogram shows the number of frequency bins exceeding chance level (> 0.5) per time bin. **b**, Per-ROI decoding accuracy, with each parcel classified independently using its time-frequency profile as features. ROIs are ranked by accuracy (colour-mapped), error bars show SEM across cross-validation repetitions, and the dotted line marks chance (0.5). **c**, Time-resolved decoding accuracy for the five most discriminative ROIs (shown on a template brain), classified using their within-band spectral profile as features. Shaded areas denote SEM across repetitions and the dashed line marks chance.

### Brain-behaviour correlations

The two positive clusters recovered by the LOSO analysis (Fig. 2b) define the time-frequency windows in which the group-level free vs load distinction generalised most reliably to individual participants. We next asked whether the *degree* of this generalisation tracked behaviour: Is the strength of the group-level separation in a given participant related to their interoceptive sensitivity and precision?

For each participant, we extracted a summary Δ*d* value from each of the two clusters and correlated it (Spearman’s rho) with their psychometric threshold and slope (Fig. 5b). Because both clusters are positive, interpretation is uniform across them: A higher summary Δ*d* means stronger correct-direction separation. A negative correlation with threshold would therefore indicate that stronger neural generalisation accompanies detection of smaller obstructions (i.e., better sensitivity) and a positive correlation the opposite. Similarly, a positive correlation with slope would indicate that stronger neural generalisation accompanies greater perceptual precision, whereas a negative correlation would indicate the opposite. These analyses were exploratory, and we report them descriptively rather than as confirmatory tests, for two main reasons. First, we had no a priori hypothesis regarding the behavioural correlates of individual clusters. Second, between-participant variance in the psychometric estimates is inherently restricted by the adaptive staircase, which converges participants onto a comparable performance level and thereby compresses the individual differences on which such correlations depend. None of them reached significance (all *p* > .05; Fig 5b). Both clusters showed positive correlations with threshold, stronger for the alpha (rho = 0.26) than the gamma gamma cluster (rho = 0.19), indicating a tendency for the group-level distinction to generalise more strongly in participants who required larger obstruction to detect a resistive load. While this direction may appear counterintuitive, it is reasonable given the adaptive design: Because stimulus magnitude was titrated to each individual’s threshold, less sensitive participants were presented with physically larger obstructions, and hence with a greater sensory difference between free and loaded breaths for the classifier to exploit. Rather than indicating that neural stronger separation accompanies poorer interoception, this pattern most likely reflects the stimulus intensity actually delivered. Correlations with slope were less consistent: Remaining positive for the alpha cluster (rho = 0.20) but reversing in sign for the gamma cluster (rho = -0.22). Slope indexes the steepness of the PF, and thus the consistency with which participants translate a given change in obstruction into a change in performance (i.e., precision).

**Fig. 5.**
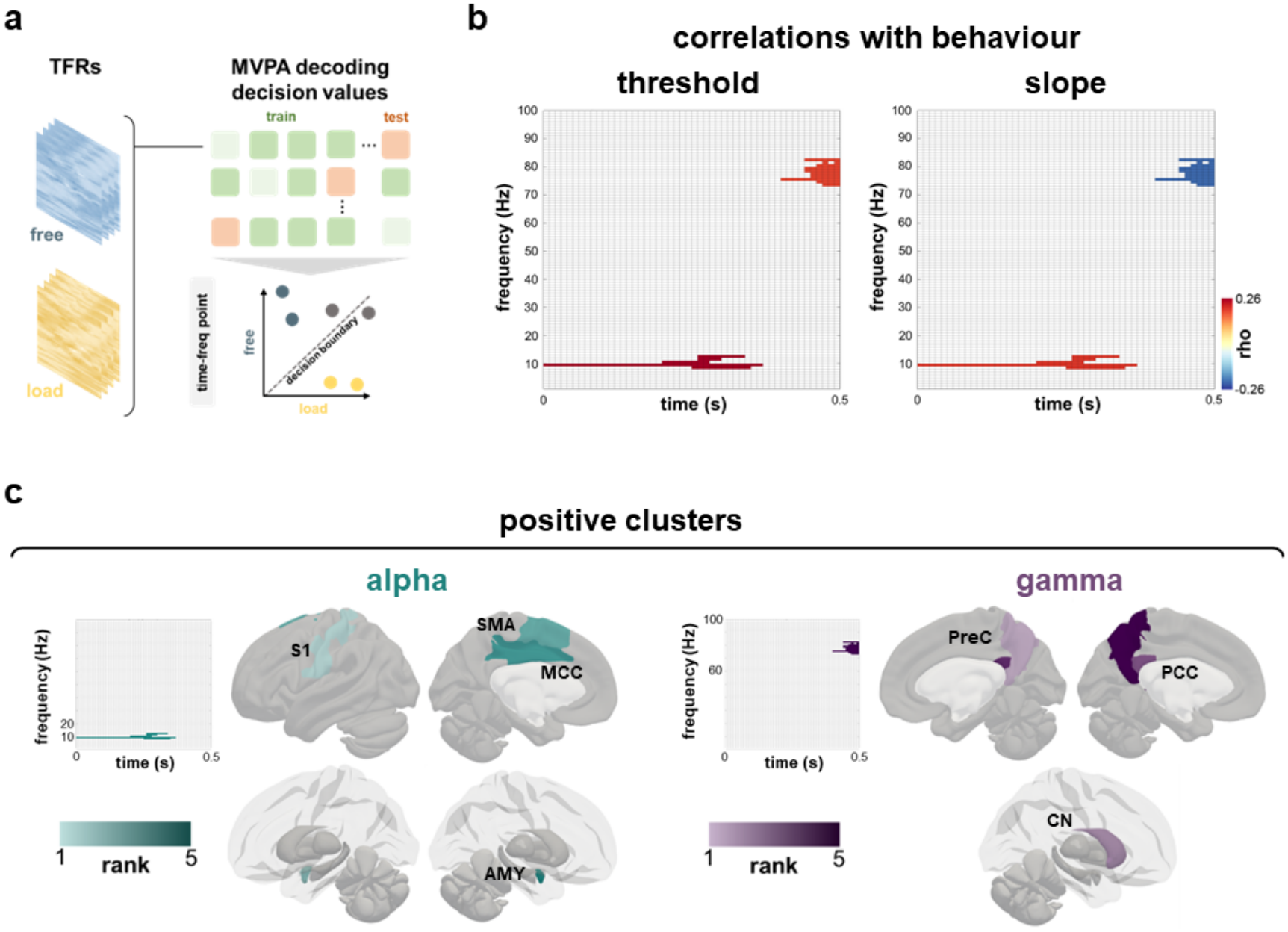
Linking spatio-spectral fingerprints to interoceptive sensitivity and precision. **a**, To quantify the extent to which neural signatures of inspiratory loads generalise across individuals, LDA-MVPA was applied using a leave-one-subject-out (LOSO) cross-validation approach. For each test participant, the classifier’s decision value was retained as a continuous, signed measure of the distance of their free and loaded data from the group-level decision boundary, at every time-frequency point. **b**, Brain-behaviour correlations for the two significant clusters identified in the *d* free vs *d* load cluster-based permutation (Fig. 2b). Cluster outlines are shown for reference only. Each cluster is filled with a single colour depicting Spearman correlations between peak Δ*d* within that cluster and psychometric estimates of threshold (left) and slope (right) **c**, Anatomical localisation of the significant clusters, alpha and gamma, showing the cortical and subcortical sources contributing to the free vs load distinction (see main text). S1: primary somatosensory cortex/postcentral gyrus, SMA: supplementary motor area, MCC: middle cingulate cortex, AMY: amygdala, PreC: precuneus, PCC: posterior cingulate cortex, CN: caudate nucleus.

To trace back the two clusters to their cortical and subcortical sources, we ranked the ROIs by the free vs load power difference within each cluster’s extent (see Methods), which revealed distinct anatomical profiles. The alpha cluster was driven by left postcentral gyrus, bilateral amygdala, left supplementary motor area, and middle cingulate - a predominantly sensorimotor-limbic configuration. The gamma cluster, by contrast, was driven by bilateral precuneus, bilateral posterior cingulate cortex, and left caudate, implicating posterior midline and striatal structures. Notably, the cingulate cortex contributed to both clusters, albeit through different subdivisions (middle in alpha, posterior in gamma), suggesting a differential role for cingulate regions in discriminating resistive loads across frequency bands.

We applied the same brain-behaviour and localisation workflow to the univariate benchmark. As reported above, the cluster-based permutation test on the ROI-averaged power spectral identified a single significant positive cluster in the gamma range. Its per-participant summary power value (maximum Δ power) showed a positive, though non-significant (all *p* > .05; rho ranging from -0.05 to 0.05), correlation with threshold and a weaker one with slope (Fig. S6b). Anatomically, this gamma cluster was driven by the bilateral precuneus, left posterior cingulate, left caudate, and left superior frontal gyrus (Fig. S6c) - sources that almost completely overlapped with those of the MVPA-derived gamma cluster, indicating convergence between the univariate and multivariate approaches in this frequency band.

## Discussion

The present study offers a first characterisation of the neural dynamics underlying respiratory interoception, combining source-level MEG with a psychophysically controlled load discrimination task. With the adaptive procedure converging reliably on individual thresholds, we show that respiratory load processing engages a distributed, frequency-specific network, comprising an early alpha-band sensorimotor-limbic component and a later gamma-band posterior midline-striatal component. This spatio-spectral pattern generalised across individuals and as such was decodable in left-out participants using an LDA classifier. Multivariate decoding also proved more sensitive than univariate analysis, which recovered only the gamma-band component. MVPA-derived neural signatures appeared to index the encoding of delivered stimulus rather than individual differences in interoceptive ability, as less sensitive participants received larger obstructions. We interpret these findings within theoretical models that conceive of respiratory sensation as an inferential process (Allen et al., 2023; Brændholt et al., 2023), in which predictions derived from motor commands are integrated with ascending afferent feedback. In predictive processing terms, the sensation of a respiratory load reflects the mismatch between the expected and the actual sensory consequences of an inspiratory effort.

At the behavioural level, respiratory interoception was assessed with the RRST (Nikolova et al., 2022), which embeds it within a psychophysical framework where each construct has a precise operational definition: Sensitivity as the perceptual threshold, precision as the slope, and metacognition as the correspondence between confidence and accuracy. This way, the RRST overcomes conventional shortcomings of respiratory load tasks (e.g. coarse steps, long testing times) through fine-grained obstruction steps, a two-interval forced choice design, and adaptive stimulus selection. Individual thresholds in our data were comparable to previous RRST studies (Banellis, et al., 2026; Banellis, et al., 2026; Nikolova et al., 2025; Stoffel et al., 2025; Tyrer et al., 2025), indicating that the task performs reliably in the MEG environment.

While the psychophysical modelling characterised individual behavioural differences in respiratory perception, our MEG analyses first asked whether inspiratory loads were represented by a common neural signature shared across individuals. Multivariate pattern analysis across 42 literature-based ROIs reliably distinguished loaded from free breaths, and a classifier trained at the group level generalised to left-out participants. This indicates that neural network activity related to processing of inspiratory loads follows a common pattern across participants rather than idiosyncratic, participant-specific patterns. Above-chance decoding was distributed across the network, with the right cerebellum (Crus II) and several subcortical structures (left putamen, thalamus and caudate) contributing most strongly. This distributed profile fits with the view that respiratory sensation emerges from interactions between sensorimotor, limbic, and subcortical systems rather than from a single ‘dyspnea centre’ (Davenport & Vovk, 2009; Jelinčić et al., 2021, 2025). Moreover, the ROIs were selected a priori from neuroimaging studies of breathlessness and loaded breathing, which predominantly measured haemodynamic responses (see Supplementary Information for the full list). The fact that these regions carried discriminative information in MEG therefore provides a cross-modal validation of this network at a much finer temporal resolution. The prominence of subcortical and cerebellar regions is consistent with their roles in respiratory processing. The thalamus relays respiratory afferent input to the cortex (Davenport & Vovk, 2009), and the basal ganglia contribute to the motor control of breathing (McKay et al., 2003). The cerebellum, consistently reported in studies of loaded breathing (Faull et al., 2018; Hayen et al., 2017; Peiffer et al., 2001), is thought to implement forward models predicting the sensory consequences of motor commands (Blakemore et al., 2001; Ito, 2008; Wolpert et al., 1998): A function directly relevant for detecting a mismatch between inspiratory effort and the resulting airflow (Isaev et al., 2002).

Previous work on the neural basis of respiratory perception has relied largely on univariate approaches. These include the RREP, obtained by averaging cortical responses to inspiratory occlusions or resistive loads (Davenport et al., 1986; von Leupoldt et al., 2010), and fMRI or positron emission tomography (PET) contrasts between loaded and unloaded breathing (Fink et al., 1996; Harrison et al., 2021 - see Supplementary Information for the full list). Such approaches test whether activity on a given sensor, voxel, or region differs on average between conditions. Multivariate pattern analysis instead asks whether the joint pattern of activity across many measurement units carries information about the experimental condition or mental state (Haxby et al., 2001; Haynes & Rees, 2006; Norman et al., 2006). Applied to time-resolved MEG data, multivariate decoding can track when such information emerges and how long it persists, at the millisecond scale (Grootswagers et al., 2017; King & Dehaene, 2014). This increased sensitivity was evident in the comparison with the univariate analysis. The cluster-based test on ROI-averaged power recovered only the late gamma-band effect, whereas our decoding analysis recovered both this effect and an earlier alpha-band component. Two properties of multivariate analysis likely account for this difference. First, a classifier can combine weak differences that are individually non-significant across many regions into a reliable joint pattern (Davis et al., 2014; Treder, 2020). Second, univariate tests are sensitive only to consistent changes in mean power, whereas multivariate classifiers can also exploit information carried by the spatial pattern of activity, including changes of opposite sign that cancel when signals are averaged (Davis et al.,2014). Importantly, both approaches localised the gamma effect to nearly identical sources, namely the precuneus, posterior cingulate cortex, and caudate. This cross-method convergence increases confidence that the gamma effect is robust and not a by-product of the decoding pipeline. The alpha effect, in contrast, appears to be carried by a distributed spatial pattern rather than by a uniform change in power, which may explain why it has not been emphasised in previous univariate work.

Combining the band-wise decoding with the cluster-based analysis of decision values, load-related information was organised into two components that differed in timing, frequency, and anatomy. The first component emerged early in the alpha-band (8-12 Hz, 0-0.36 s post inspiration onset). The cluster-based analysis localised it to the postcentral gyrus, SMA, bilateral amygdala, and MCC. The band-wise ranking highlighted the left insula, postcentral gyrus, putamen, SMA, and ACC. The two analyses overlap only partly, but both point to a combination of sensorimotor and limbic regions. This combination maps onto the dual-pathway model of respiratory sensation introduced by Davenport & Vovk (2009): A sensory-discriminative route reaching the somatosensory cortex and an affective route engaging the amygdala, insula, and cingulate cortex. Both routes appeared within the same early window, suggesting that the discriminative and affective aspects of a respiratory load are processed in parallel rather than sequentially. The involvement of the SMA is consistent with the view that resistive loads, which mainly evoke sensations of effort, are perceived partly through corollary discharge of the inspiratory motor command (Chen et al., 1992; Lansing et al., 2009). Its early engagement also matches EEG evidence of SMA activation preceding broader frontal involvement during loaded breathing (Hudson et al., 2018; Raux et al., 2007). In addition, in the model proposed by Assi and colleagues (2026), this region receives input from the anterior insula and supports motor adjustments to the load, which run in parallel with perception. The timing of this component also overlaps with the early RREP waveforms Nf/P1 and N1, which are thought to reflect the arrival and initial cortical processing of respiratory afferent input (Davenport et al., 1986, 1996; Logie et al., 1998). The regional time courses of decoding accuracy point to a further distinction within this early stage. Decoding in the insula and putamen was transient, waxing and waning around chance-level, whereas decoding in the SMA, postcentral gyrus, and ACC was more sustained. One possibility is that the transient insular signal reflects interoceptive mismatch (Assi et al., 2026; Jelinčić & von Leupoldt, 2026; Wang et al., 2019), consistent with the proposed role of the insula as a hub for interoceptive prediction errors (Allen, 2020; Barrett & Simmons, 2015; Seth, 2013). Because our ROI spanned the whole insula, however, it pooled across functionally distinct subregions recently identified with intracranial recordings (Quabs et al., 2026), which may have diluted subregion-specific signals and contributed to the intermittent decoding. The sustained load signature in sensorimotor and cingulate regions may instead reflect an ongoing representation of the motor effort and somatosensory feedback associated with the loaded breath (Assi et al., 2026). However, because single-ROI decoding time courses are noisy, this distinction should be considered tentative.

The second component emerged later in the gamma-band (73-82 Hz, 0.4-0.5 s post inspiration onset) and was localised to the precuneus, PCC, and caudate. Interestingly, the caudate and cerebellum, already prominent in the network-wide ranking, were also informative in the gamma-band. This configuration suggests a higher-order stage of processing: The precuneus and PCC have been associated with self-referential processing and the representation of the bodily self (Blanke, 2012; Lyu et al., 2023; Northoff et al., 2006), and the caudate with the evaluation of evidence and the formation of perceptual decisions (Ding & Gold, 2010, 2013; Forstmann et al., 2008; Yartsev et al., 2018). In a 2IFC task, this component may therefore reflect the formation of the decision rather than sensory encoding as such. Its timing supports this reading: It falls after the range of the RREP P3, an evoked potential linked to the cognitive evaluation of respiratory stimuli (Chan et al., 2014; von Leupoldt et al., 2010). As mentioned previously, the contribution of the cerebellum and other deep structures is consistent with neuroimaging studies of respiratory challenge, which report cerebellar, thalamic, and basal ganglia involvement during resistive loading and air hunger (Evans et al., 2002; Gozal et al., 1995; Isaev et al., 2002; Parsons et al., 2001). The two components also mapped back onto different subdivisions of the cingulate cortex, namely MCC in the early alpha component and the PCC in the late gamma component. This is consistent with the functional differentiation along the cingulate cortex (Vogt, 2005, 2016). The MCC contains cingulate motor areas and is implicated in motor control and action selection (Picard & Strick, 1996), salience processing (Seeley et al., 2007), and the affective dimension of aversive bodily sensations (Rainville et al., 1997; Shackman et al., 2011). Taken together, these findings can be framed within the predictive processing accounts of interoception and dyspnea (Allen et al., 2023; Barrett & Simmons, 2015; Marlow et al., 2019; Owens et al., 2018; Seth, 2013). In the efferent-reafferent mismatch account, breathlessness arises when afferent feedback fails to match the outgoing motor command (Assi et al., 2026; Schwartzstein et al., 1990). In predictive processing terms, corollary discharge from motor regions such as the SMA provides the prediction, the mechanoreceptor feedback relayed to the somatosensory cortex grants the input, and the mismatch induced by the load constitutes the prediction error (Adams et al., 2013; Davenport et al., 1986; Raux et al., 2007). The early alpha component, which spans both the SMA and the postcentral gyrus, is therefore where such a comparison would be expected to occur. The cerebellum, which is thought to compare efference copies of motor commands with incoming sensory feedback to generate prediction errors (Spampinato et al., 2026; Wolpert et al., 1998), may contribute to this comparison as well. Notably, cerebellar Purkinje cell activity can entrain respiratory rhythms in mice (Romano et al., 2020), and short-latency cerebello-thalamo-striatal pathways (Bostan & Strick, 2018; Chen et al., 2014) offer a route by which cerebellar predictions could shape the later evaluation of sensory evidence in the striatum. Alpha oscillations are thought to gate the flow of sensory information by regulating cortical excitability (Chalas et al., 2026; Chapeton et al., 2019; Iemi et al., 2022; Jensen & Mazaheri, 2010). More generally, alpha and beta rhythms have been linked to feedback signalling of predictions and their precision, while gamma rhythms to forward signalling of prediction errors (Arnal & Giraud, 2012; Bastos et al., 2012; Bastos et al., 2015; Michalareas et al., 2016; Sedley et al., 2016). Within this view, the early alpha component may reflect the adjustment of gain (‘precision-weighting’) on incoming respiratory afferents, regulating the impact of unexpected feedback (Feldman & Friston, 2010). The late gamma component, in turn, may index “residual error” reaching higher order regions (e.g. PCC and caudate), where it contributes to updating beliefs about respiratory states and to making a perceptual decision. Our findings also partially align with the spectral organisation of the respiroceptive hierarchy proposed by (Jelinčić et al., 2021), in which slower rhythms in limbic regions relay afferent signals, while faster rhythms characterise higher cortical levels and the cerebellum. Importantly, the precision adjustments attributed to the alpha component are thought to be regulated by neuromodulatory systems, including the locus coeruleus-noradrenaline system (LC-NA) (Aston-Jones & Cohen, 2005; Berther, Saltafossi, & Kluger, 2026; Feldman & Friston, 2010). Consistent with this, beta-adrenergic blockade selectively increased the precision of respiratory judgements without affecting sensitivity or metacognition (Tyrer et al., 2025). Arousal-related signalling may therefore shape the precision of respiratory perception, although whether this operates through the gain mechanisms indexed by alpha activity remains to be tested. However, this interpretation remains speculative, as late, higher-order gamma effects are not readily explained by the canonical view of gamma prediction errors as early sensory responses (Bastos et al., 2012; Sedley et al., 2016). Alternatively, both components may partly reflect the greater salience of loaded breaths, which could capture attention (Foxe & Snyder, 2011; Jensen et al., 2007). Because attention is formalised as a precision modulator within predictive processing (Feldman & Friston, 2010), the two accounts are not mutually exclusive. Since an investigation of canonical microcircuits requires experimental manipulation of stimulus predictability, subsequent paradigms varying the predictability of respiratory loads are needed to test whether the alpha and gamma components dissociate as prediction and prediction errors, respectively.

Finally, we explored whether the strength of neural load discrimination related to individual differences in respiratory perception. None of these exploratory correlations reached significance. However, the weak trend towards stronger neural separation (Δ*d*) in less sensitive participants is informative. Under the adaptive staircase procedure, less sensitive participants converged on higher thresholds and therefore received physically greater obstructions during the task. Thus, a parsimonious explanation is that the decoder primarily reads out the magnitude of the delivered stimulus, that is, sensory encoding, rather than individual interoceptive ability. This distinguishes ‘representing that a breath was loaded’ from ‘perceiving, reporting and evaluating that load’ - levels of processing that could be central in interoceptive research (Suksasilp & Garfinkel, 2022). Such a dissociation contrasts with the evidence that cortical microstructure in insular, cingulate, and somatosensory regions scales with respiratory sensitivity and precision (Nikolova et al., 2025). Structural measures, however, may capture stable, trait-like differences, whereas our decoding index was primarily driven by the magnitude of the delivered stimulus. Lastly, the correlation with the psychometric slope showed opposite signs in the alpha and gamma clusters, which may hint at a frequency-specific relationship with perceptual precision, but given its non-significance it should not be over-interpreted. Another possible reason for this dissociation is suggested by Assi and colleagues (2026): In their work, local evoked high-frequency activity was modulated by perception in several regions, yet only directed connectivity from the anterior insula to the orbitofrontal cortex tracked both detection accuracy and sensitivity. Our Δ*d* index summarises the discriminability of local spatio-spectral patterns and is, by definition, insensitive to such directed coupling. It therefore remains an open question whether the link between neural activity and individual respiratory perception depends on communication between areas rather on local activity.

Two limitations of the behavioural measures constrain these analyses. First, the adaptive procedure produced a narrow threshold distribution, most likely limiting between-participant variance available for brain-behaviour correlations. Second, thresholds were expressed as percentage of obstruction, which relates nonlinearly to airway resistance, so small differences near threshold may correspond to substantial differences in the physical load. The relationship between obstruction and resistance has been shown to follow a consistent log-linear pattern (Nikolova et al., 2022), and our task standardised duration across trials through visual pacing. Nevertheless, individual differences in inhalation force can still affect airflow and pressure within the breathing circuit (Nikolova et al., 2025). Future studies could address both issues by recording airflow and mouth pressure alongside obstruction level. This would allow thresholds to be expressed in terms of the load actually experienced, reducing bias from individual breathing variations and potentially revealing differences masked by the obstruction scale. It would also provide a more precise covariate for relating neural measures to respiratory perception, for instance to test directly whether neural separation scales with the delivered load. Interestingly, participants breathed orally through a mouthpiece, which leaves open the pathways through which respiratory signals reach the regions identified here. Since respiration-brain coupling in limbic regions depends largely on nasal airflow via the olfactory system (Kluger & Gross, 2021; Zelano et al., 2016), a nasal variant of the present task could disentangle olfactory-driven coupling from the mechanoreceptive and motor pathways thought to convey respiratory loads.

In conclusion, this study advances our understanding of respiratory interoception by characterising how the brain represents respiratory loads at millisecond resolution. Load processing engaged a distributed, frequency-specific network whose activity was shared across individuals, yet did not track individual differences in respiratory perception. This suggests that the neural encoding of a bodily signal and its conscious appraisal are partly dissociable, a gap central to interoception (Suksasilp & Garfinkel, 2022; Tallon-Baudry et al., 2026) and to the clinical experience of breathlessness (Harrison et al., 2021; Jelinčić & von Leupoldt, 2021; Jelinčić et al., 2025). By identifying where, when, and in which frequency bands respiratory loads are encoded, our findings provide concrete targets for future studies. These could examine how this encoding is transformed into conscious perception, and whether this transformation is altered in conditions where reported breathlessness does not match physiological impairment, such as anxiety disorders (Paulus et al., 2019).

## Methods

### Participants

Thirty-six right-handed volunteers (18 female, age 31.33 ± 12.52 y [mean ± SD]) participated in the study. Self-reported sex or gender of participants did not play a role in the experimental design of the study. All participants reported having no respiratory or neurological disease and gave written informed consent prior to all experimental procedures. The study was approved by the local ethics committee of the University of Münster (approval ID 2023-006-f-S).

### RRST device

The RRST apparatus consists of a 3D-printed housing that secures a section of flexible silicone tubing against a wedge. The tubing is connected to a hospital-grade respiratory circuit via custom-fit couplers. The wedge is connected to a step motor, which moves it in discrete steps to produce compression or relaxation of the tubing (Fig. 1b). Using Matlab 2024 (The Mathworks, Inc., Natick, United States), commands to move the wedge to positions corresponding to varying percentages of airway obstruction were determined by a psychophysical staircase (see Task section below) and sent to the microcontroller via Psychtoolbox 3 (Brainard, 1997; Pelli, 1997) through a USB-A to micro-USB connection (Nikolova et al., 2022). To minimise electrical interference, the entire device was enclosed in a shielded box fabricated from the same mu metal as the magnetically shielded MEG chamber (Fig. S1a).

### Procedure

Participants were seated upright in a magnetically shielded room while we simultaneously recorded respiration, ECG, and MEG data. MEG data were acquired using a 275-channel whole-head system (OMEGA 275, VSM Medtech Ltd., Vancouver, Canada) and continuously recorded at a sampling frequency of 600 Hz. To minimise head movement, the participants’ heads were stabilised with cotton pads inside the MEG helmet. To keep the RRST equipment in place, participants wore a 3D-printed, mask-like support to hold the mouthpiece so that they were not required to tense any facial muscles for support. The silicone tubing and T-valve were secured to the MEG gantry to prevent participants from touching or adjusting them. Participants were instructed to breathe through a single-use mouthpiece connected to a Hans Rudolph 2-way non-rebreathing T-valve. Prior to the main task, participants completed a tutorial phase (approximately 5 minutes) to familiarise themselves with the apparatus, the breathing procedure, and the response method. The experimental session lasted ninety minutes, including preparation and the tutorial, and was divided into 5 blocks with two-minute breaks in between to prevent fatigue and avoid hyperventilation.

### MRI acquisition and co-registration

For MEG source localisation, we obtained high-resolution structural magnetic resonance imaging (MRI) scans in a 3T Magnetom Prisma scanner (Siemens, Erlangen, Germany). Anatomical images were acquired using a standard Siemens 3D T1-weighted whole-brain MPRAGE imaging sequence (1×1×1 mm voxel size, TR = 2,130ms, TE = 3.51 ms, 256 × 256 mm field of view, 192 sagittal slices). MRI measurement was conducted in supine position to reduce head movements, and gadolinium markers were placed at the nasion as well as left and right distal outer ear canal positions for landmark-based co-registration of MEG and MRI coordinate systems.

Co-registration of structural T1 MRIs to the MEG coordinate system was done for each participant by initial identification of three anatomical landmarks (nasion, left and right pre-auricular points) in their individual MRI. Using the implemented segmentation algorithms in Fieldtrip and SPM12, individual head models were constructed from anatomical MRIs. A solution of the forward model was computed using the realistically-shaped single-shell volume conductor model (Nolte, 2003) with a 5 mm grid defined in the Automated Anatomical Labeling (AAL) template brain (Tzourio-Mazoyer et al., 2002) after linear transformation to the individual MRI.

### Task

The RRST task uses psi, a Bayesian psychophysical procedure implemented in the Palamedes toolbox (Prins & Kingdom, 2018), to adaptively estimate individual psychometric function parameters for the detection of inspiratory loads. A Weibull psychometric function was assumed, with the location parameter (α) representing the stimulus level corresponding to the estimated threshold (α) and the slope parameter (β) representing the steepness of the function. The stimulus range comprised 36 equally spaced resistance levels ranging from 0 to 17 mm of wedge obstruction. The posterior distribution was represented on a 72-point grid for both α (0-17 mm) and β (0-7), while the guess rate (γ) was fixed at 0.50 and the lapse rate (λ) at 0.03. On each trial, the psi method selected the resistance level expected to yield the greatest information gain about the unknown psychometric function parameters. In practice, on each trial participants viewed a circular cue instructing them to prepare to inhale (duration 1.5 s). The circle then flashed and began expanding, prompting participants to inhale sharply and shallowly as the circle expanded for 1.8 s. After exhaling (duration 2 s), participants took a second guided inhalation. Crucially, in one of the two breaths (pseudo-randomly assigned) the compression wedge remained at resting baseline (0% obstruction) with no added resistance, while the other breath had some level of compression determined by the adaptive procedure. Note that the motor also performed mock movements during the non-obstructed trials so that participants could not tell free from loaded breaths by motor activity. Participants were then asked to decide whether the first or the second breath was more difficult and to rate how confident they were in their decision, from “guess” (i.e., 1) to “certain” (i.e., 8) using left and right buttons of a response box held in their right hand, and confirming their answer with a thumb press. The maximum response time was 3 s for the decision and 5 s for the confidence rating (Fig. 1a). If no response was provided during this decision time, the trial was repeated. Participants performed a total of 100 trials, with the two-minute breaks at intervals of 20 trials. Each block of 20 trials lasted 427.12 ± 72.54 s on average (mean ± SD), depending on individual response speed. Prior to each break, participants rated how aversive they found the task stimuli choosing between “not unpleasant” and “very unpleasant”. At the end of the session, participants responded to subjective experience questions assessing “dizziness/ light-headedness”, “breathlessness”, and “presence of asthma symptoms”.

### Behavioural analysis

Behavioural data were preprocessed and analysed using Matlab and R (version 4.5.3, R Core Team). We applied a Bayesian hierarchical model (Courtin et al., 2026; Gelman & Hill, 2006; McGlothlin & Viele, 2018; Tyrer et al., 2025), fitted with the *brms* package (Bürkner, 2017), employing a Weibull cumulative PF (Eq. 1) to get participants’ accuracy on the binary decision as a function of the resistive load (indicated by *x*). Three individual-wise parameters were estimated using the following PF:

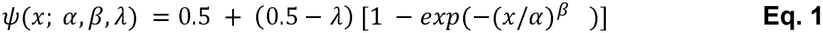

The guess rate was fixed at 0.5 to reflect chance performance in the two-alternative task. The threshold or parameter α corresponds to the interoceptive sensitivity (i.e., the stimulus scale of the function, with lower values reflecting higher sensitivity), the slope or parameter β captures the steepness of the function (i.e., precision of perceptual discrimination), and the lapse rate λ accounts for attentional lapses. All three parameters were modelled with participant-level random effects, and empirically informed priors were placed on the population- and participant-level terms (Courtin et al., 2026). From the fitted function, we derived the perceptual threshold as the stimulus level yielding 75% correct responses (Eq. 2), obtained by inverting *ψ*:

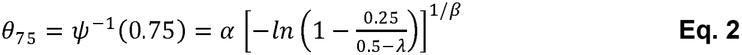

To further characterise type 1 task performance, we examined whether RTs and stimulus levels differed between accuracy levels. For each participant, median RTs and mean stimulus levels were computed separately for correct and incorrect trials. Differences were assessed using paired samples *t*-tests. Metacognitive sensitivity was estimated as the type 2 aROC curve, a nonparametric measure indexing the relationship between metacognitive “hits” and “misses” (Fleming & Lau, 2014; Fleming et al., 2010). For each participant, trials were sorted into confidence-by-accuracy counts (Maniscalco & Lau, 2012) from which the aROC was computed.

### MEG and respiration preprocessing

All MEG and respiratory data preprocessing was done in Fieldtrip (Oostenveld et al., 2011) for Matlab. As a first step during preprocessing, we adapted the synthetic gradiometer order to the third order for better MEG noise balancing (*ft_denoise_synthetic*). Power line artefacts were removed using a discrete Fourier transform (DFT) filter on the line frequency of 50 Hz plus harmonics (including spectrum interpolation; dftfilter argument in *ft_preprocessing*). Next, bad channels were identified semi-automatically by means of amplitude and kurtosis criteria and subsequently repaired with cubic spline interpolation. We then used independent component analysis (ICA) to capture eye blinks and cardiac artefacts (*ft_componentanalysis* with 20 extracted components). On average, artefacts were manually identified in 3.27 ± 0.82 components (M ± SD) per participant and removed from the data. Finally, continuous MEG data were segmented to a [-1 - 1] s interval around inhalation cue onset and resampled to 300 Hz.

### Extraction of MEG time series in source space

For source-space MEG analyses, we extracted neural time series from a total of n = 116 parcels from the AAL atlas (Tzourio-Mazoyer et al., 2002). Source reconstruction was performed using the linearly constrained minimum variance beamformer approach (LCMV; Van Veen et al., 1997), where the lambda regularisation parameter was set to 5%. This approach estimates a spatial filter for each location of the 5-mm grid along the direction yielding maximum power. A single LCMV beamformer was used to estimate the parcel-level time series across all trials and conditions. A total of 42 parcels of interest were selected based on previous works on respiroception and inspiratory load detection tasks (see Supplementary Information for the full list).

### Head movement correction

In order to rule out head movement as a potential confound in our analyses, we used a GLM-based compensation procedure established by Stolk and colleagues (2013). This method uses the accurate online head movement tracking that is performed by our acquisition system during MEG recordings. This leads to six continuous signals (temporally aligned with the MEG signal) that represent the x, y, and z coordinates of the head centre (H_x_, H_y_, H_z_) and the three rotation angles (H_ψ_, H_θ_, H_φ_) which together fully describe head movement. We constructed a regression model comprising these six ‘raw’ signals as well as their derivatives and, from these 12 signals, the first-, second-, and third-order non-linear regressors to compute a total of 36 head movement-related regression weights (using a third-order polynomial fit to remove slow drifts). This regression analysis was performed on single-parcel time courses after source reconstruction (see above), removing signal components that can be explained by translation or rotation of the head with respect to the MEG sensors.

### Time-frequency decomposition and multivariate pattern analysis (MVPA)

Our multivariate decoding approach was based on time-frequency representations (TFRs) of the source-localised neural time series. TFRs were computed using wavelet convolution along with a dpss multitaper (frequency range 1-100 Hz, 2 Hz smoothing) on the time domain data (separately for free and loaded stimuli) in a time interval of [-0.2 - 1] s relative to the onset of inhalation.

For the first set of group-level MVPAs, we first tested *when* free and loaded breaths could be decoded within the interoceptive network. Baseline-corrected TFRs were submitted to a linear discriminant analysis (LDA) classifier implemented in MVPA-Light (Treder, 2020) within Fieldtrip (mvpa and lda arguments in *ft_freqstatistics*). Using activity across an a priori set of ROIs (see Extraction of MEG time series in source space) as features (z-scored, followed by principal component analysis, PCA, retaining 10 components), we decoded free and loaded conditions at each time-frequency point within a post stimulus window ranging from [0 - 0.5] s and across the full frequency range (1-100 Hz). The [0 - 0.5] s time window post inhalation onset was chosen to ensure that the stepper motor was still, thus ruling out any remaining electric artefacts from the RRST device within the MEG chamber. Classification accuracy was estimated via stratified 10-fold cross-validation repeated 10 times, and averaged across repetitions, with 0.5 as the theoretical chance level (Fig. 2a). Then, two complementary MVPAs were run on the same data. To identify *where* in the brain we could reliably decode free vs loaded breaths, we ranked ROIs by their decoding accuracy, using each region’s full time X frequency pattern as features. To define the *spectral profile* of decoding, we repeated both the time-frequency and ROI-ranking analyses within canonical frequency bands (delta, 1-4 Hz; theta, 4-7 Hz; alpha, 7-14 Hz; beta, 14-40 Hz; gamma, 40-100 Hz), and additionally extracted time-resolved decoding accuracy for the five most informative ROIs in each band.

Finally, to assess how well the group-level free vs load distinction generalised to unseen individuals, we computed individual decision values using a leave-one subject-out (LOSO) approach. An LDA classifier was iteratively trained to distinguish free from loaded breaths on the data from all-but-one participants and tested on the left-out participant, at each time-frequency point. As in the previous analyses, ROI activity served as features (z-scored, followed by PCA retaining 10 components), over the post-inhalation window [0 - 0.5 s] and the full frequency range (1-100 Hz). For each left-out participant, this yielded two signed decision values (*d*) per time-frequency point (Fig. 5a) - The distance of their free and of their loaded data from the group-level LDA decision boundary (positive *d* and negative *d* corresponding to free and load class, respectively). Their difference (Δ*d* = *d* free - *d* load) provided a continuous, individual index of how well, and in which direction, the group-level pattern separated the two conditions: Large positive Δ*d* reflected strong correct-direction separation (free data classified free-like and load data load-like), Δ*d* near zero indicated no reliable separation, and negative Δ*d* a reversed distinction.

### Trial locking to inspiratory onsets

To ensure that single-trial time-frequency representations were precisely time-locked to participants’ actual inspiratory onsets, we adjusted the trial timing based on first and second derivatives of the respiratory trace. In the rare cases where t = 0 (inspiration onset) plus 0.5 s exceeded the 0.8 s duration of obstruction delivery (i.e., when participants started inhaling later than 0.3 s past the inspiratory cue), respective trials were removed (which amounted to a total of 2.6% of all trials).

### Statistical analysis

Group-level significance was evaluated using cluster-based permutation tests implemented via Fieldtrip’s *ft_freqstatistics* function. Dependent-samples *t*-tests were computed at each time-frequency point, contrasting the LOSO *d* obtained for free vs loaded trials (i.e., testing Δ*d* against zero). Because the *d* were derived from a classifier trained to separate the two conditions in a known direction, only the positive tail was of interest: positive Δ*d* indicates that the group-level pattern generalised to the left-out participant in the correct direction whereas the negative values would indicate inverted mapping. Tests were therefore only one-sided (positive tail). Resulting *t*-values were thresholded at *p* = .05, and temporally and spectrally adjacent significant data points were grouped into clusters. Each cluster’s summary statistic was defined as its weighted cluster mass, and condition labels were randomly permuted k = 5000 times to generate a null distribution. Original cluster statistics were then compared against the permuted null distribution and clusters exceeding the 95^th^ percentile of the null (*p* < .05) were deemed statistically significant.

To relate these neural patterns to behaviour, we extracted an individual summary value from each significant cluster: The maximum Δ*d* within positive clusters. These summary values were then correlated (Spearman’s rho) with participants’ psychometric estimates (i.e., threshold and slope). Finally, to anatomically localise each significant cluster, we quantified how strongly each ROI contributed to it: Free vs load power differences were averaged within the cluster’s time-frequency extent and expressed as *t*-value across participants. The top five contributing regions were mapped onto the AAL atlas to reveal the underlying brain networks.

To verify that multivariate approach provided a more sensitive readout of the free vs load distinction than conventional univariate analyses, we ran an equivalent cluster-based permutation test directly on the raw source-level power spectra (with all other parameters regarding time and frequency identical to the MVPA approach). Free and loaded TFRs were averaged across ROIs and contrasted using dependent-sample *t*-tests over the same time-frequency window. Here, in contrast to the *d* -related analysis, no directional hypothesis could be formulated - Since a given condition may be associated with either increased or decreased power at any given frequency - so tests were two-sided, with clusters considered significant if they exceeded the 97.5^th^ percentile of the permutation distribution (*p* < .025, k = 5000 permutations, cluster-forming threshold *p* < .05).

## Acknowledgements

The authors would like to thank Karin Wilken, Ute Trompeter, Hildegard Deitermann, and Katja Brinkmann for their assistance during data collection. We are grateful to Joachim Gross for methodological discussions on our multivariate decoding applications. LB is supported by a Lundbeck Foundation Postdoctoral Fellowship (grant ID R483-2024-1777). MGA is supported by the European Union (ERC StG No. ERC-2020-StG-948788). DSK is supported by the European Union (ERC StG No. 101162169), DFG (grant ID TRR460/01), and the IZKF programme of the University of Münster (grant ID Klu3/002/26).

## Author contributions

Conceptualisation: MS, MGA, DSK; Methodology: MS, TB, NN, DSK; Investigation: MS; Writing - Original Draft: MS; Writing - Review and Editing: MS, TB, JF, RB, LB, NN, MGA, DSK; Visualisation: MS, TB, RB, DSK; Funding Acquisition: LB, MGA, DSK.

