## Supplementary Information for "Decoding neural dynamics of respiratory interoception"

**Parcels of interest.** The 42 parcels of interest, selected bilaterally, comprised the following regions (defined according to the AAL atlas [^1^](https://sciwheel.com/work/citation?ids=448637&pre=&suf=&sa=0)): Superior Frontal Gyrus, Middle Frontal Gyrus, Inferior Frontal Gyrus (Opercular Part), Supplementary Motor Area, Insula, Anterior Cingulate Gyrus, Middle Cingulate Gyrus, Posterior Cingulate Gyrus, Amygdala, Postcentral Gyrus, Supramarginal Gyrus, Precuneus, Caudate Nucleus, Putamen, Thalamus, Cerebellum Crus 1 and 2, Cerebellum Lobule 6, Cerebellum Lobule 7b, Cerebellum Lobule 8, Cerebellum Lobule 10. The selection was informed by the following studies: [^2–10^](https://sciwheel.com/work/citation?ids=19021245,16600844,11987003,17756081,16570416,7864847,17756078,16570410,15108693&pre=&pre=&pre=&pre=&pre=&pre=&pre=&pre=&pre=&suf=&suf=&suf=&suf=&suf=&suf=&suf=&suf=&suf=&sa=0,0,0,0,0,0,0,0,0).

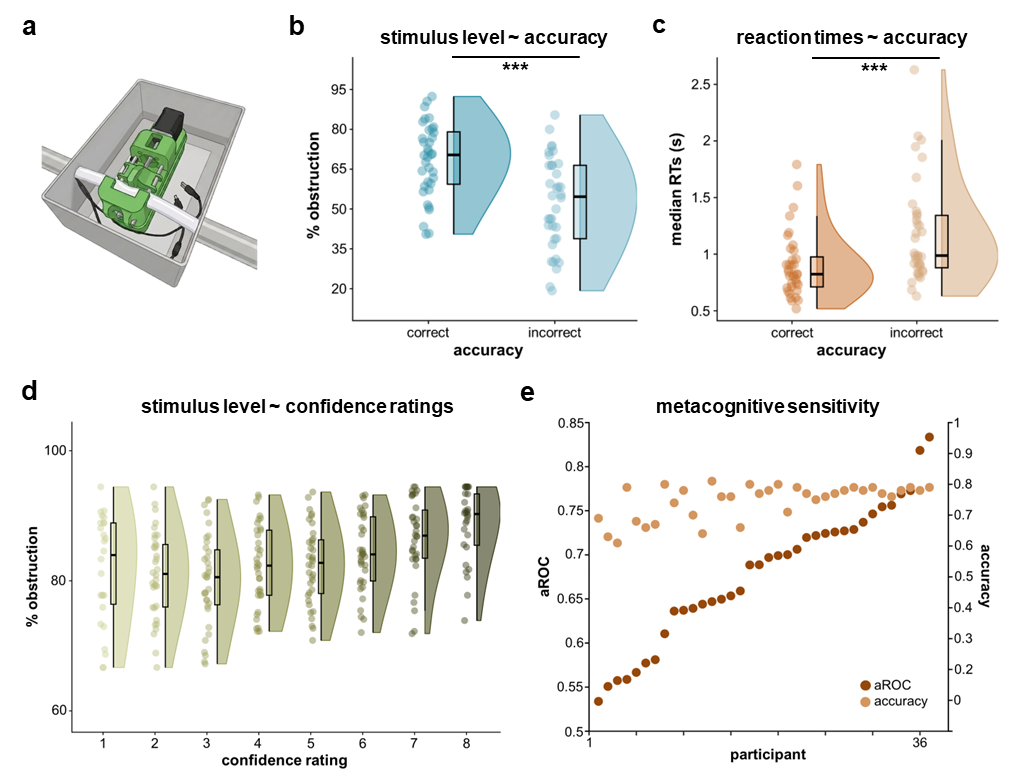

**Fig. S1. Device setup and type 1/type 2 performance. a**, The RRST apparatus enclosed within a mu metal shielded box inside the magnetically shielded room. The shielding minimises electromagnetic interference from the step motor and microcontroller during MEG acquisition. The silicone tubing exits the box to connect to the respiratory circuit, while USB cable provides communication with the stimulation computer. **b**, Average stimulus levels presented for each participant, for correct and incorrect trials, indicating that stimuli were easier (i.e., greater % obstruction) on correct trials (*t*(35) = 14.57, *p* < .001). **c**, Median reaction times (RTs) computed for each participant, for correct and incorrect trials, showing that responses were faster on correct trials (*t*(35) = -5.98, *p* < .001). **d**, Stimulus levels binned by confidence rating (1-8). A linear mixed-effect model (LMEM) revealed a significant positive association between confidence ratings and stimulus levels, with more certain ratings paired with increased resistance (β = 0.20, SE = 0.03, *t*(263) = 6.15, *p* < .001). **e**, Metacognitive sensitivity (type 2 performance) and perceptual accuracy (type 1 performance) per participant. Each point represents one participant, sorted in ascending order of aROC (dark orange). Corresponding accuracy (light orange) remained relatively stable across participants and was largely independent of metacognitive performance, which instead showed substantial variation.

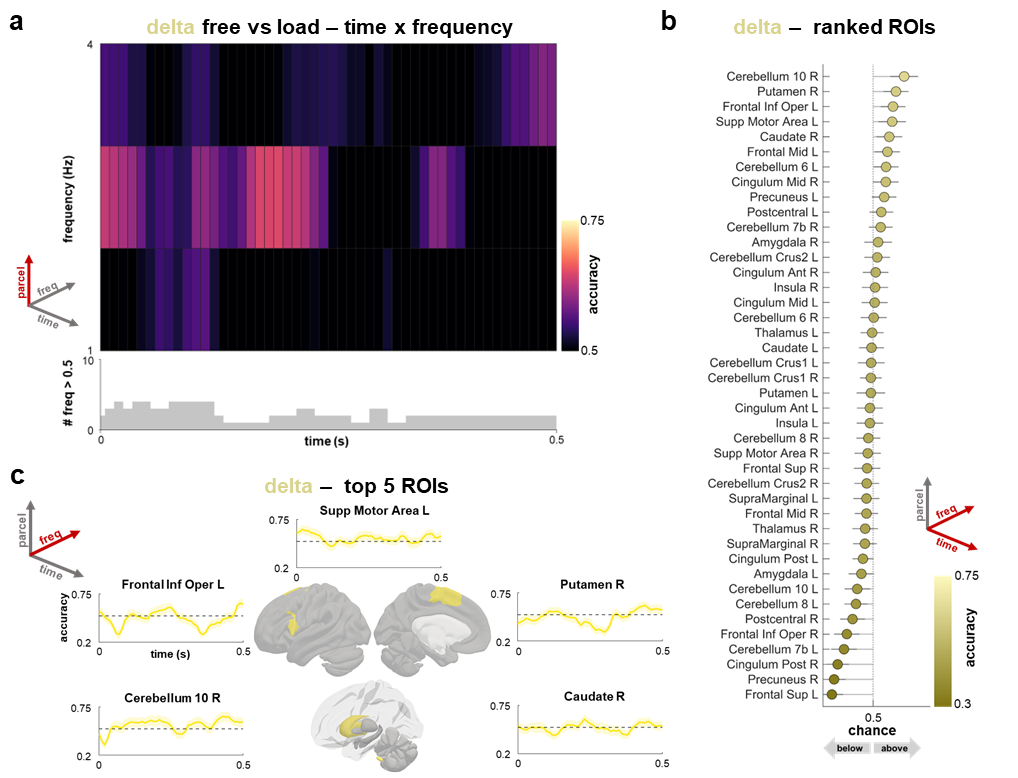

**Fig. S2. Delta-band decoding of free vs loaded breaths. a**, Top: Time-frequency accuracy map showing cross-validated LDA decoding accuracy at each time-frequency point (delta-band: 1-4 Hz), using the 42 ROIs as features. Bottom: Histogram shows the number of frequency bins exceeding chance level (> 0.5) per time bin. **b**, Per-ROI decoding accuracy, with each parcel classified independently using its time-frequency profile as features. ROIs are ranked by accuracy (colour-mapped), error bars show SEM across cross-validation repetitions, and the dotted line marks chance (0.5). **c**, Time-resolved decoding accuracy for the five most discriminative ROIs (shown on a template brain), classified using their within-band spectral profile as features. Shaded areas denote SEM across repetitions and the dashed line marks chance.

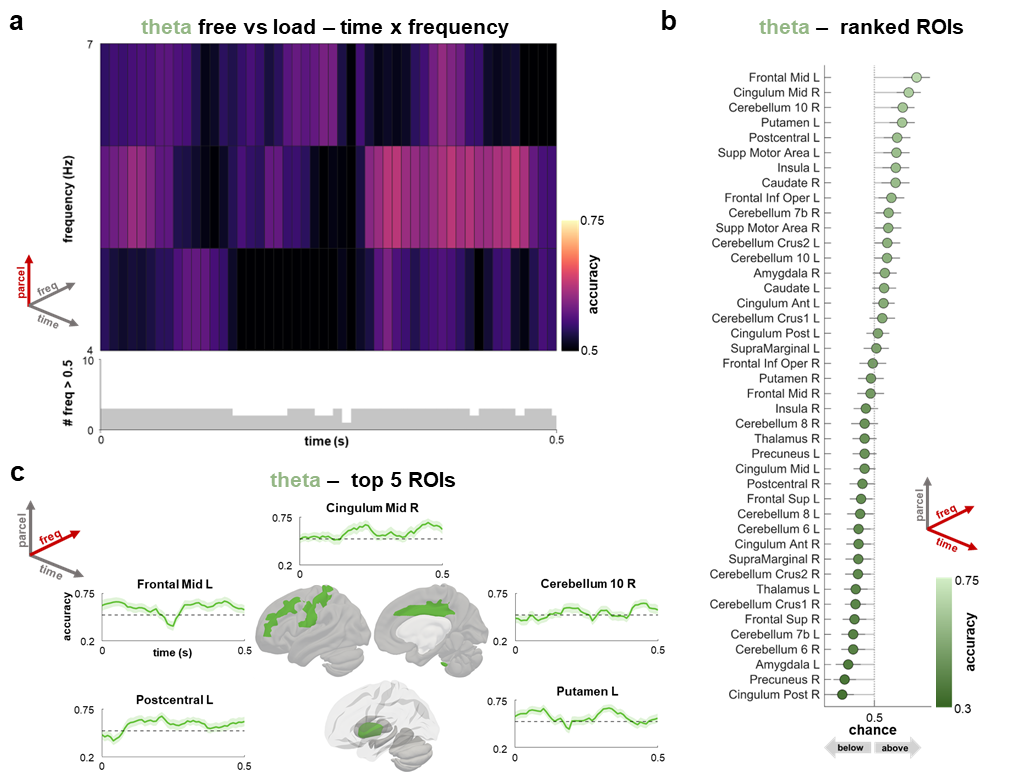

**Fig. S3. Theta-band decoding of free vs loaded breaths. a**, Top: Time-frequency accuracy map showing cross-validated LDA decoding accuracy at each time-frequency point (theta-band: 4-7 Hz), using the 42 ROIs as features. Bottom: Histogram shows the number of frequency bins exceeding chance level (> 0.5) per time bin. **b**, Per-ROI decoding accuracy, with each parcel classified independently using its time-frequency profile as features. ROIs are ranked by accuracy (colour-mapped), error bars show SEM across cross-validation repetitions, and the dotted line marks chance (0.5). **c**, Time-resolved decoding accuracy for the five most discriminative ROIs (shown on a template brain), classified using their within-band spectral profile as features. Shaded areas denote SEM across repetitions and the dashed line marks chance.

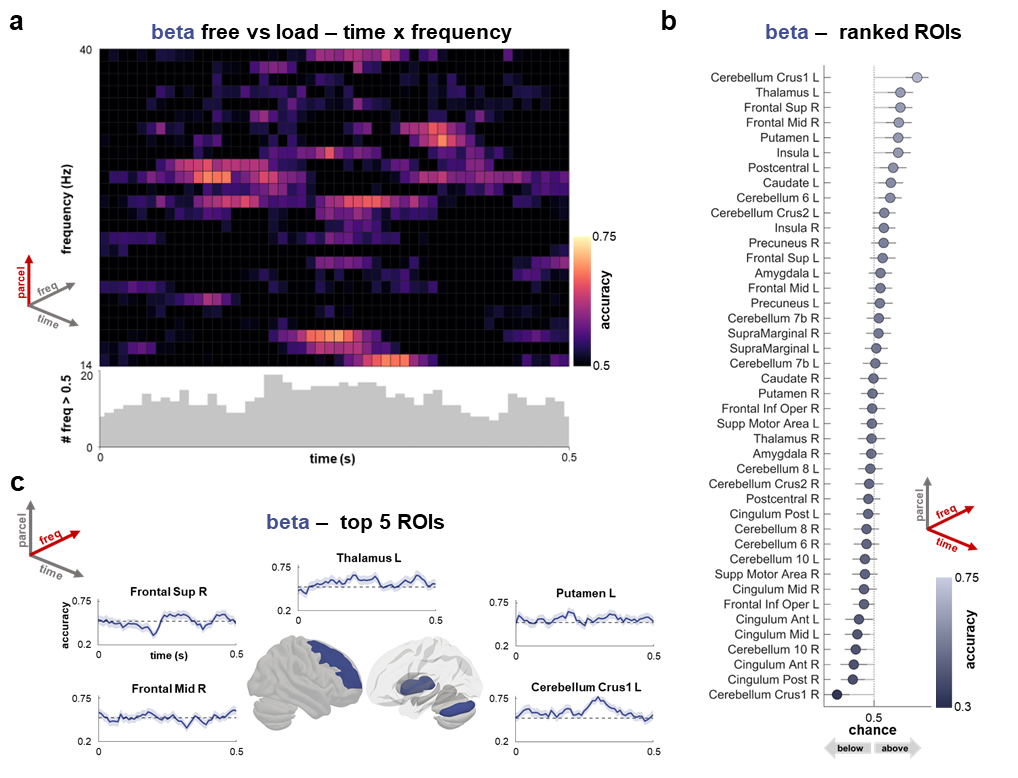

**Fig. S4. Beta-band decoding of free vs loaded breaths. a**, Top: Time-frequency accuracy map showing cross-validated LDA decoding accuracy at each time-frequency point (beta-band: 14-40 Hz), using the 42 ROIs as features. Bottom: Histogram shows the number of frequency bins exceeding chance level (> 0.5) per time bin. **b**, Per-ROI decoding accuracy, with each parcel classified independently using its time-frequency profile as features. ROIs are ranked by accuracy (colour-mapped), error bars show SEM across cross-validation repetitions, and the dotted line marks chance (0.5). **c**, Time-resolved decoding accuracy for the five most discriminative ROIs (shown on a template brain), classified using their within-band spectral profile as features. Shaded areas denote SEM across repetitions and the dashed line marks chance.

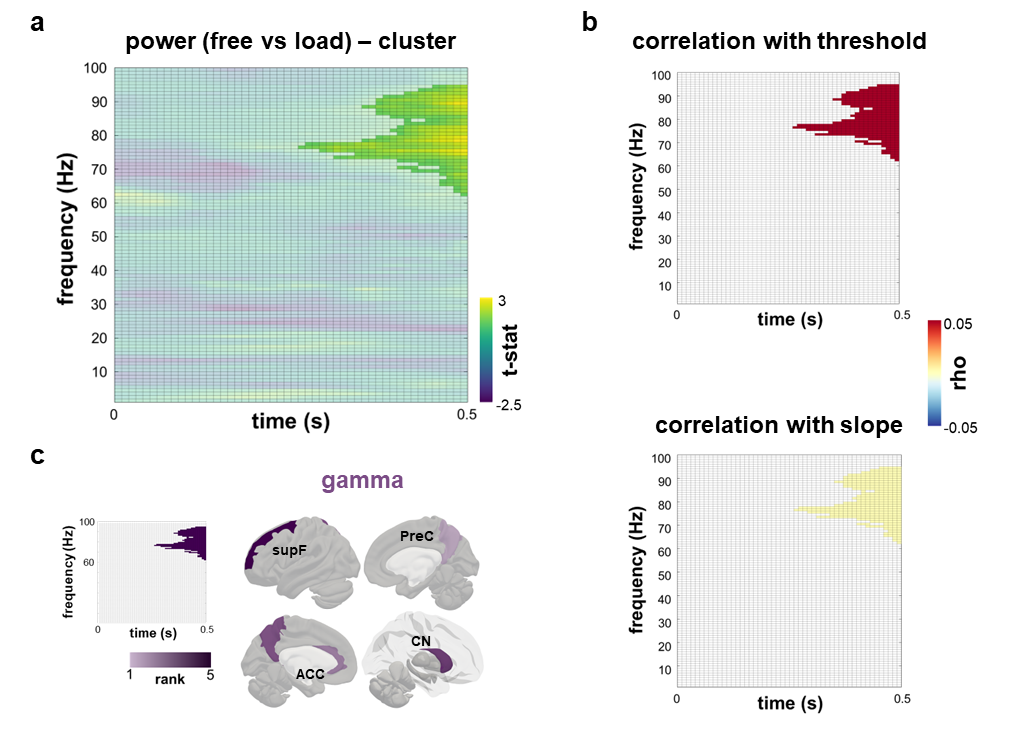

**Fig. S5. Spectrograms cluster and their relationship with respiroception.** **a**, Cluster-corrected time-frequency t-statistics contrasting individual TFRs for free and loaded breaths. **b**, Per-participant brain-behaviour correlations. Colours depict Spearman correlations between individual threshold (top), slope (bottom) estimates respectively, and peak Δ power for the positive cluster. **c**, Anatomical localisation of the significant positive cluster (free > load power). The time frequency insets mark the cluster’s extent, colour-coded by frequency band alongside the corresponding cortical and subcortical sources. The Gamma cluster is driven by Precuneus R, Cingulum Ant L, Precuneus L, Caudate L, Frontal Sup L.
